# NeuroBind: *De novo* design of protein binders against arbitrary targets with programmable properties

**DOI:** 10.64898/2026.11.30.769921

**Authors:** Keaun Amani, Danial Gharaie Amirabadi

## Abstract

The programmable design of high-affinity protein binders remains a central challenge in protein engineering, requiring the simultaneous optimization of molecular recognition, structural stability, and developability. Here, we introduce NeuroBind, a multimodal, closed-loop framework for *de novo* binder generation and automated affinity maturation. NeuroBind integrates deep learning, evolutionary constraints, and physics-based evaluation to guide the design of antibodies, nanobodies, scFvs, and peptides, with support for chemically modified targets and user-defined biophysical objectives. Its dedicated Affinity Module incorporates predicted binding affinity directly into candidate evaluation and optimization, achieving an absolute Spearman correlation of 0.635 with experimentally measured K_D_. Using 2,640 binder–target pairs from ProteinBase, we characterize associations between computational metrics and experimental binding and expression outcomes. Separately, we compare NeuroBind with BoltzGen, RFdiffusion3, RFAntibody, and FreeBindCraft across IL-6, PD-L1, and TNF-α. Among the top 10 designs in each evaluated group, NeuroBind achieves the highest median predicted interface confidence, as measured by minimum ipSAE, in seven of nine target–modality combinations, outperforming all evaluated competing methods for VHH nanobody and Fab antibody design across all three targets. By unifying binder generation, affinity estimation, and property-aware refinement, NeuroBind provides an accessible platform for programmable binder discovery across diverse protein architectures.

**Graphical Abstract:** 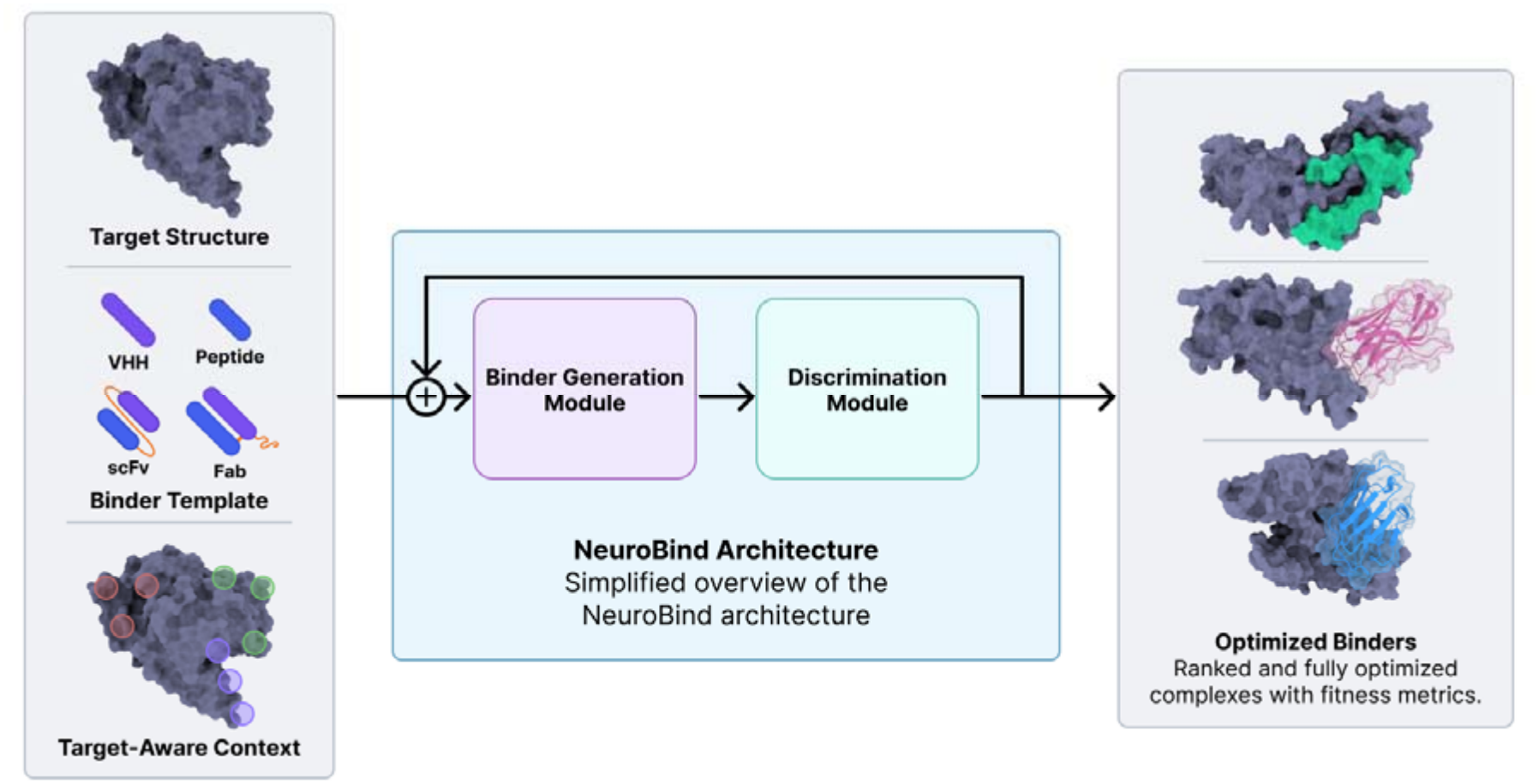

## Introduction

The ability to rationally design protein-based binders such as antibodies, nanobodies, single-chain variable fragments (scFvs), and peptides holds transformative potential across a wide range of biomedical applications, including targeted therapeutics, diagnostics, and molecular imaging (Carter & Lazar, 2018; Muyldermans, 2013). These binders can selectively recognize and bind to specific protein targets with high affinity, enabling precise modulation of biological pathways. However, the design of *de novo* binders against arbitrary targets remains a formidable challenge due to the astronomical size of the conformational and sequence search spaces involved, especially when optimizing for multiple properties such as binding affinity, solubility, immunogenicity, specificity, and thermal or solvent stability (Jain *et al*., 2017).

Conventional methods for binder discovery often rely on laborious and time-consuming experimental techniques such as phage display, yeast display, and immunization-based screening, which can require screening of millions of candidates to find a handful of viable hits (Hoogenboom, 2005; Kim *et al*., 2023). These experimental approaches are further constrained by their dependency on existing scaffold libraries, their limited ability to optimize multiple developability traits simultaneously, and their inefficiency when targeting complex or novel antigens, such as multi-subunit protein assemblies or membrane-bound receptors (Zambrano *et al*., 2022).

Recent advances in machine learning (ML) have begun to shift the paradigm of protein binder design. Models like RFdiffusion (Watson *et al*., 2023) and ProteinMPNN (Dauparas *et al*., 2022) have shown promise in generating candidate protein structures or sequences from scratch.

However, many of these tools rely exclusively on ML-based sampling strategies without integrating rigorous biophysical constraints, resulting in designs that may be structurally plausible yet biologically implausible or functionally unstable.

For instance, RFdiffusion generates protein backbones via diffusion modeling but does not impose energetic or developability constraints, often producing conformations with poor side-chain packing or steric clashes when assessed under force-field relaxation (Watson *et al*., 2023).

Similarly, DiffAb, while effective at generating antibody CDR loops, optimizes solely for geometric plausibility without explicit evaluation of folding energy or aggregation risk, limiting the biological realism of its designs (Luo *et al*., 2022).

BindCraft combines AlphaFold-guided binder generation, ProteinMPNN sequence optimization, and structural evaluation to produce *de novo* protein binders. Its original implementation includes PyRosetta-based relaxation and energetic filtering alongside interface-confidence and surface-property assessments (Pacesa *et al*., 2025). In this study, we used FreeBindCraft (cytokineking, n.d.), a modified implementation that makes PyRosetta optional, and report these results under the BindCraft label. Performance depended on the target: this implementation produced high-confidence designs for IL-6 and PD-L1 but did not return TNF-α designs within the allocated computational time.

Existing binder-design approaches support an expanding range of targets and modalities, although their supported architectures, design constraints, and optimization objectives differ. NeuroBind brings diverse binder modalities into a unified framework that combines guided generation, affinity estimation, and programmable property optimization.

Collectively, these limitations highlight the gap that NeuroBind addresses by coupling deep generative modeling with explicit physical and evolutionary constraints to ensure both structural and biological plausibility.

In this study, we present NeuroBind, a novel hybrid model purpose-built to overcome the limitations of both experimental and purely ML-based binder design approaches. NeuroBind is a multimodal algorithm capable of designing high-affinity protein-based binders of virtually any modality against arbitrary protein targets and complexes, including macrocyclic modalities or other binders featuring covalent peptide bonds between their N- and C-termini. Importantly, NeuroBind also supports targets containing chemically modified residues, including post-translational modifications (PTMs), enabling binder design against biologically relevant molecular states that may not be adequately represented by canonical amino acid sequences alone. This capability enables the targeting of modification-dependent epitopes and structurally distinct protein states associated with processes such as phosphorylation, glycosylation, and other residue-level modifications. NeuroBind generates structurally and energetically favorable binders while directly optimizing for key developability properties, including solubility, stability, low aggregation propensity, and low immunogenicity.

NeuroBind generates binders with estimated affinities in the low-nanomolar range and, in some cases, below. Its dedicated Affinity Module incorporates predicted binding affinity into candidate evaluation and optimization. When benchmarked against experimentally measured K_D_ values, the module achieved an absolute Spearman rank correlation of 0.635 (Figure 3A), supporting its utility for affinity-based candidate prioritization.

Altogether, NeuroBind offers a robust, accurate, and accessible framework for *de novo* binder generation. Through its hybrid design, NeuroBind pushes beyond the capabilities of purely ML-based models like RFdiffusion and establishes a competitive framework for programmable protein binder design. As we demonstrate in this work, NeuroBind not only expands the accessible design space for therapeutic binders but also democratizes binder discovery by making these tools available to researchers directly through the Neurosnap platform (Neurosnap Inc., 2022).

### NeuroBind Architecture

#### Binder Generation Module

The NeuroBind architecture begins with three core inputs:

1. **Target Structure:** Can be a single protein, nucleic acid, or a multi-component complex.
2. **Template Binder Structure:** Such as an antibody Fab, nanobody (VHH), scFv, or peptide scaffold.
3. **Design Constraints:** Including user-specified hotspots, epitope/paratope definitions, potential energy constraints, residue modifications, and other optional design specifications.

These inputs feed into the Binder Generation Module, the generative backbone of NeuroBind. This module performs guided sampling of candidate binders, using a series of learned biases that shape the sampling distribution toward functional, developable outcomes. These include explicit biases for key therapeutic properties: binding affinity, solubility, thermal and solvent stability, and low immunogenicity.

Unlike conventional approaches that rely on large-scale, blind sampling followed by *post hoc* screening, often yielding vast libraries of mediocre or unusable candidates, NeuroBind actively steers the generative process toward solutions that satisfy predefined biochemical and biophysical criteria. This focused generative strategy greatly increases the efficiency of the design pipeline and reduces reliance on chance.

As illustrated in Figure 1, the Binder Generation Module (Generator) works in tandem with the Discrimination Module (Discriminator) in Figure 2, forming a tightly integrated loop. The Generator proposes candidate sequences and structures, ranked by an internal score, which are then evaluated by the Discriminator. High-scoring candidates are cycled back into the Generator to inform and refine subsequent sampling, creating a feedback loop that promotes continuous improvement of design quality.

**Figure 1.**
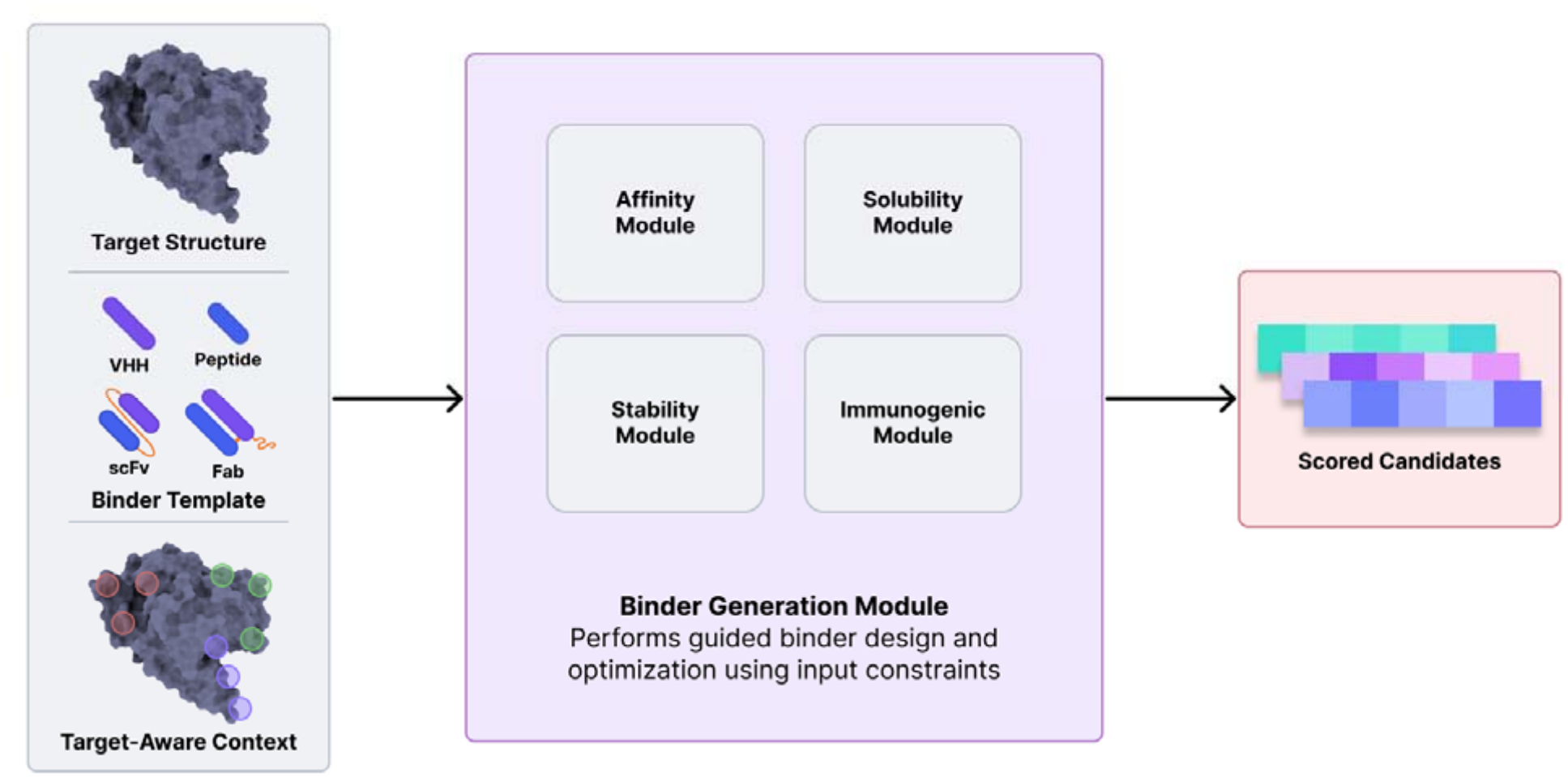
Outline of NeuroBind’s Binder Generation Module. User inputs are first processed by the Binder Generation Module, which produces initial binder designs. These designs are then forwarded to the Discrimination Module for further evaluation and refinement.

**Figure 2.**
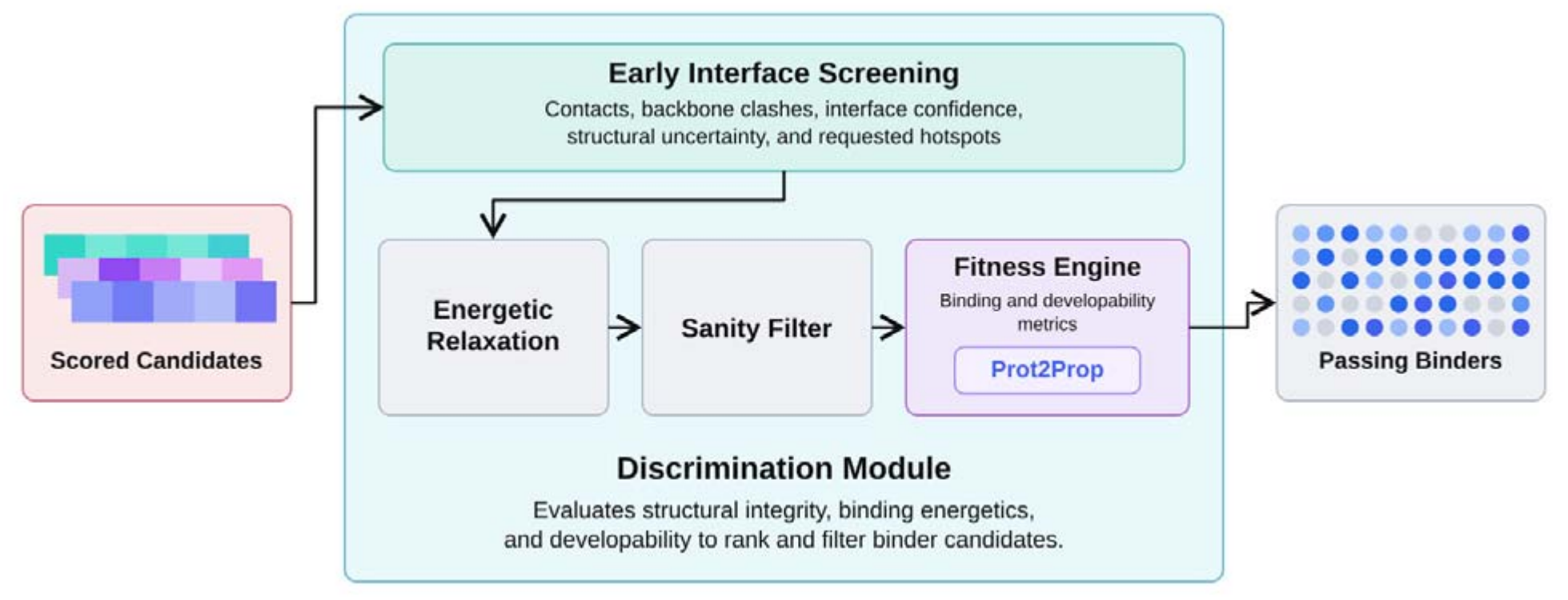
Outline of NeuroBind’s Discrimination Module. The Discrimination Module is responsible for evaluating and filtering binder candidates based on their predicted binding quality and developability. It functions as a multi-criteria screening system that assesses whether a binder is fit to proceed based on structural integrity, binding energetics, and biochemical desirability. High-scoring candidates are retained and cycled back into the generation loop for further refinement.

**Figure 3.**
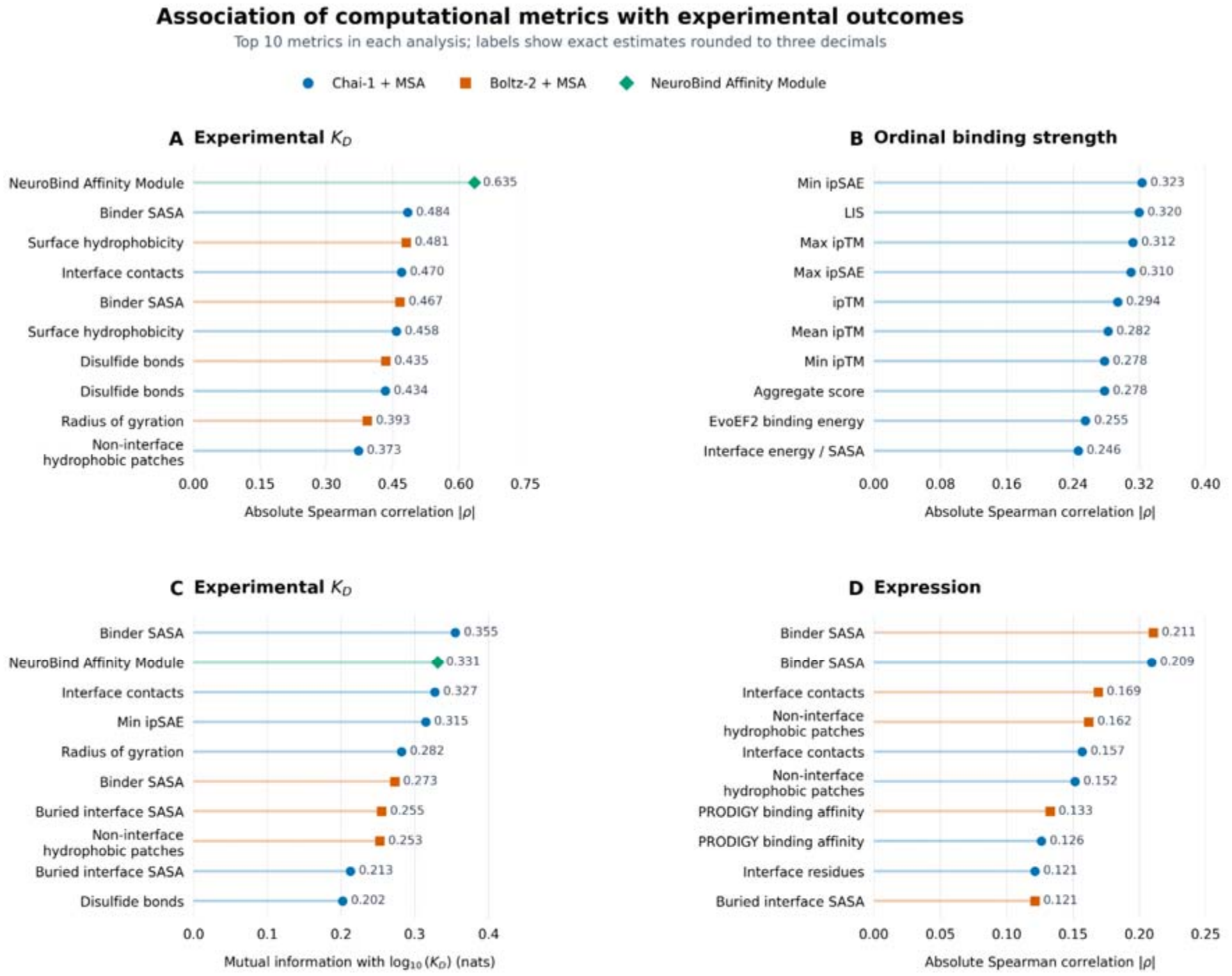
Associations between computational metrics and experimental outcomes. Panels show (A) absolute Spearman correlation with experimentally measured K_D_, including the NeuroBind Affinity Module; (B) absolute Spearman correlation with ordinal binding strength, encoded as No Binding = 0, Weak = 1, Medium = 2, and Strong = 3; (C) mutual information with log_10_(K_D_); and (D) absolute Spearman correlation with binary expression status. Each panel displays the 10 highest-ranked eligible metrics, with the NeuroBind Affinity Module included in panels A and C. Colors and symbols distinguish Chai-1 with MSA (blue circles), Boltz-2 with MSA (orange squares), and the NeuroBind Affinity Module (green diamond). Numerical labels give estimates rounded to three decimal places. Axis ranges differ between panels; mutual information is reported in nats. Complete Spearman correlation results are provided in Supplementary Tables S1A–S1C, and mutual-information estimates are provided in Supplementary Table S2. Sample sizes are specified in the corresponding table descriptions.

This architecture enables NeuroBind to operate as a closed-loop, property-aware design engine, capable of producing high-quality binders tailored to the target and guided by user or task-specific constraints. The result is a set of candidate binders that are not only predicted to strongly bind their target but are also tuned for downstream manufacturability and therapeutic relevance.

### Discrimination Module

The Discrimination Module (Figure 2) is tasked with evaluating the fitness of candidate binders based on their ability to form tight, stable, and functional interactions with the specified target. It receives two key inputs, the target–binder complex structures proposed by the Binder Generation Module, and associated generative scores reflecting predicted design quality and property compliance. Prior to computationally expensive energetic evaluations, candidates undergo preliminary interface screening based on intermolecular contacts, backbone clashes, interface confidence, structural uncertainty, and compliance with user-specified hotspots. Surviving candidates proceed through the three primary stages described below.

1. **Energetic Relaxation** Each input complex undergoes structural refinement using established physics-based force fields, such as Amber14 (Case *et al*., 2014). This step ensures that the geometries and interactions of candidate complexes are physically realistic and energetically favorable. Relaxation also helps resolve steric clashes and improves the robustness of downstream evaluations (Mirdita *et al*., 2022).
2. **Sanity Filter** Post-relaxation, candidates are screened through a Sanity Filter, which eliminates sequences or structures that violate fundamental design constraints. This includes removal of binders with:
  ⍰ Poor stereochemistry (e.g., steric clashes, unfavorable bond geometry, unphysical backbone torsions)
  ⍰ Undesirable backbone or side-chain conformations
  ⍰ Excessive motif or residue repeats
  ⍰ Unfavorable energetic profiles or anomalous poses
  ⍰ Low-confidence generative scores
  ⍰ Failure to satisfy user-specified hotspot constraints
3. **Fitness Engine** Surviving candidates are then passed through the Fitness Engine, which integrates metrics from multiple stages of the pipeline, including relaxed binding energy, interaction surface area, intermolecular bond information, and predicted binding affinity. Key developability properties, including solubility, thermal stability, folding stability, aggregation propensity, expression yield, and material production, are predicted using Prot2Prop (Gharaie Amirabadi *et al*., 2026), a structure-informed multitask protein property prediction model. These metrics are integrated into a final fitness score used to rank and prioritize candidates.

The top-ranked candidates are recycled back into the Binder Generation Module, allowing for further refinement and guided sampling. Selection of refinement candidates accounts for both sequence diversity and diversity in target contact sites, encouraging the exploration of multiple design families rather than premature convergence toward a single solution. This feedback loop operates within explicit computational budgets governing proposal attempts, structure prediction calls, overall runtime, and individual worker execution times. Optimization terminates upon budget exhaustion or when no significant improvements are observed, with computational resources reserved for independent finalist validation.

## Results

### Evaluation Criteria

NeuroBind was evaluated using structural, energetic, and developability metrics. Experimental associations were assessed using ProteinBase (Adaptyv Bio, n.d.), with 2,640 binder–target pairs across 24 targets, including 833 EGFR-targeted entries. Ordinal binding-strength labels were available for 2,630 entries, quantitative K_D_ measurements for 108, and expression annotations for 2,637. We assessed 53 computational metrics using Spearman correlation and mutual information (Figure 3). These included ipSAE (Dunbrack, 2025), the Local Interaction Score or LIS (Kim *et al*., 2024), pDockQ (Bryant *et al*., 2022), pDockQ2 (Zhu *et al*., 2023), EvoEF2 binding energy and complex stability (Huang *et al*., 2020), and PRODIGY binding affinity (Xue *et al*., 2016). NeuroBind designs were separately benchmarked against BoltzGen, RFAntibody, RFdiffusion3, and BindCraft.

All designs were evaluated using a unified computational post-processing pipeline (see Data & Code Availability). Complete correlations with experimental binding strength, measured K_D_, and expression are provided in Supplementary Tables S1A–S1C, respectively. Mutual-information estimates are reported in Supplementary Table S2, and numerical summaries of the comparative design benchmark are provided in Supplementary Table S3.

### Correlation of Computational Metrics with Experimental Outcomes

To assess the relationships between computational metrics and experimental binder performance, we used Spearman rank correlation and mutual information (MI). Spearman correlation measures monotonic associations between metric values and experimental outcomes, whereas MI captures both monotonic and non-monotonic dependencies. We evaluated absolute Spearman correlations with measured K_D_, ordinal binding strength, and binary expression status, together with MI between computational metrics and log_10_(K_D_). These complementary analyses identify metrics associated with binding affinity and expression without assuming a linear relationship.

Among individual metrics, Chai-1 MSA binder SASA, Boltz-2 MSA surface hydrophobicity, and Chai-1 MSA interface contacts showed the highest absolute Spearman correlations with experimental K_D_, with values of 0.484, 0.481, and 0.470, respectively. The NeuroBind Affinity Module achieved a higher absolute Spearman correlation of 0.635 (Figure 3A). For ordinal binding strength, encoded as No Binding = 0, Weak = 1, Medium = 2, and Strong = 3, the highest-ranked individual metrics were Chai-1 MSA minimum ipSAE, LIS, and maximum ipTM, with absolute Spearman correlations of 0.323, 0.320, and 0.312, respectively (Figure 3B). These results distinguish metrics associated with variation in measured affinity from those most informative for ranking broader binding-strength classes. Complete metric rankings for measured K_D_ and ordinal binding strength are provided in Supplementary Tables S1B and S1A, respectively.

The MI analysis provided complementary evidence of affinity-relevant associations. The NeuroBind Affinity Module achieved an MI estimate of 0.331 nats, ranking second among all evaluated metrics (Figure 3C). Among individual computational metrics, Chai-1 MSA binder SASA, interface contacts, and minimum ipSAE had the highest MI with log_10_(K_D_). Binder SASA and interface contacts ranked highly in both the Spearman and MI analyses, while minimum ipSAE also ranked highest for ordinal binding strength. Together, these findings support the use of complementary affinity estimates and structural and interface-confidence metrics for candidate prioritization. Complete MI estimates are provided in Supplementary Table S2.

Associations with expression were weaker. Boltz-2 MSA and Chai-1 MSA binder SASA showed the highest absolute Spearman correlations with binary expression status, at 0.211 and 0.209, respectively (Figure 3D). However, the expression labels were highly imbalanced, limiting the interpretation and generalizability of these associations. Complete correlations with expression status are provided in Supplementary Table S1C.

### Comparative Performance of NeuroBind Across Key Metrics

We compared NeuroBind with BoltzGen (Stark *et al*., 2025), BindCraft (Pacesa *et al*., 2025), RFAntibody (Bennett *et al*., 2026), and RFdiffusion3 (Butcher *et al*., 2025) across three targets (IL-6, PD-L1, and TNF-α) and three binder modalities (peptides, VHH nanobodies, and Fab antibodies). BindCraft results were generated using FreeBindCraft (cytokineking, n.d.). We evaluated designs from all methods using BindFilter, a Neurosnap workflow that predicts the structure of each target–binder complex and scores the predicted interface. We used Chai-1 (Chai Discovery, 2024) as the structure prediction backend, with multiple sequence alignments enabled, one diffusion sample, 200 diffusion steps, 200 sampling steps, six recycles, and no restraints. Comparisons included the available target–modality combinations for each method.

Comparative performance was summarized using minimum ipSAE, which showed the highest absolute Spearman correlation with ordinal binding strength among the individual metrics evaluated in Figure 3B and ranked among the most informative individual metrics by mutual information with experimental K_D_ in Figure 3C. Designs were ranked separately within each method–target–modality group, and the 10 highest-scoring designs were selected. NeuroBind achieved the highest median minimum ipSAE across all three targets in both the VHH and Fab modalities. For peptides, NeuroBind outperformed BoltzGen and RFdiffusion3 across all evaluated targets and approached the higher median scores achieved by BindCraft for IL-6 and PD-L1. Figure 4 shows medians and interquartile ranges, with numerical summaries provided in Supplementary Table S3.

**Figure 4.**
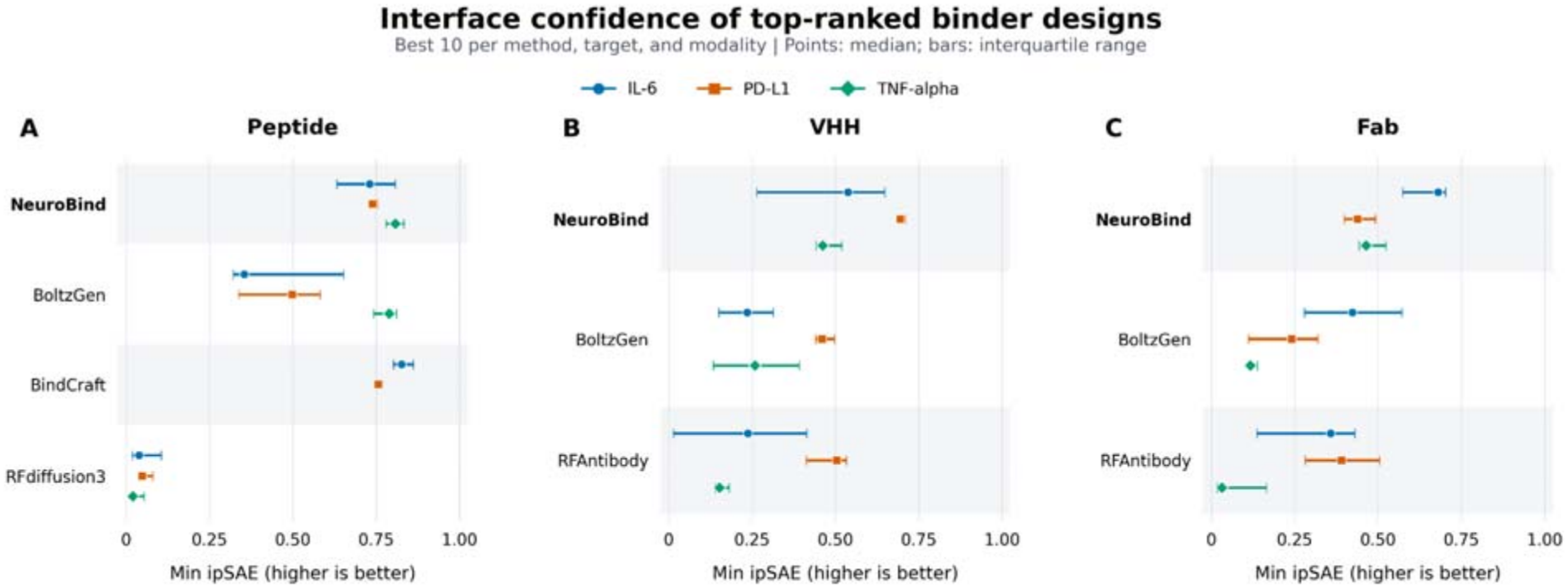
Interface confidence of top-ranked binder designs across design methods. Minimum ipSAE scores for the top 10 designs per method and target are shown for (A) peptides, (B) VHH nanobodies, and (C) Fab antibodies. Designs were ranked separately within each method–target–modality group. Symbols denote IL-6 (blue circles), PD-L1 (orange squares), and TNF-alpha (green diamonds). Points indicate medians; horizontal bars span the 25th–75th percentiles. Higher scores indicate greater predicted interface confidence. No TNF-alpha BindCraft results were available because BindCraft did not produce results within the allocated time. Numerical summaries for each method–target–modality group are provided in Supplementary Table S3. BindCraft denotes the FreeBindCraft implementation used in this study.

These results support NeuroBind’s ability to generate designs with high predicted interface confidence across distinct binder architectures, with particularly consistent performance for VHH and Fab designs. Beyond the three modalities evaluated here, NeuroBind’s scaffold-flexible framework supports binder generation and affinity maturation across a broader range of protein-based architectures.

### Concluding Remarks

In this work, we introduced NeuroBind, a next-generation hybrid framework for the design of *de novo* protein-based binders against arbitrary targets. By combining deep learning, evolutionary priors, and physics-based evaluation into a closed-loop architecture, NeuroBind advances the state of binder design beyond traditional machine learning models and purely empirical discovery methods.

NeuroBind integrates binder generation and evaluation within a closed-loop framework, enabling iterative refinement, property-aware sampling, and automated affinity maturation. Alongside predicted binding affinity, its optimization framework incorporates developability objectives, including solubility, stability, aggregation propensity, and immunogenicity. In the computational comparison presented here, NeuroBind achieved consistently high predicted interface confidence across binder classes, with particularly strong performance for VHH nanobodies and Fab antibodies.

Through its availability on the Neurosnap platform, NeuroBind provides researchers with an accessible framework for progressing from molecular targets to computationally designed and prioritized binder candidates. Its support for diverse binder modalities, programmable developability properties, and chemically modified targets further broadens the range of design problems that can be addressed within a unified framework. Together, these capabilities position NeuroBind as a versatile approach for computational binder design, with potential applications across therapeutic discovery, synthetic biology, diagnostics, and protein engineering.

## Data & Code Availability

All computational metrics described were calculated using either the open-source neurosnap-tools package (github.com/NeurosnapInc/neurosnap/) or directly through the Neurosnap platform. The complex structures, structure scores, experimental annotations, and computational metrics supporting this study are available at http://neurosnap.ai/assets/static/neurobind_paper_data.tar.gz.

## Author Contributions

K.A. and D.G.A. jointly developed and trained NeuroBind, as well as conceptualized and performed *in silico* experiments including variant generation, characterization, and docking experiments.

## Ethics Declarations

Both authors are affiliated with Neurosnap Inc. and K.A. is the CEO of Neurosnap Inc., which will benefit financially from the development and validation of NeuroBind as a tool in its suite of bioinformatic services.

## Supplementary Information

### Overview of Supplementary Analyses

This supplementary section provides methodological details and numerical results supporting the NeuroBind study. Tables S1A–S1C report absolute Spearman correlations between computational metrics and ordinal binding strength, measured K_D_, and expression status, respectively. Table S2 reports mutual information with log_10_(K_D_), and Table S3 summarizes interface confidence for the top-ranked designs across methods, targets, and binder modalities.

### Structure Prediction and Multiple Sequence Alignments

For the experimental-outcome analyses, structures were predicted using Chai-1 (Chai Discovery, 2024) and Boltz-2 (Passaro *et al*., 2025) with 10 recycling steps, two models, and 200 sampling steps. Multiple sequence alignments were generated against ColabFoldDB (Mirdita *et al*., 2022) using MMseqs2 (Steinegger & Söding, 2017) through Neurosnap’s MSA server. The separate design-method comparison used the Chai-1 settings specified in the main text.

### Design-Method Comparison Settings

The following settings were used to generate candidate binders for the comparative analysis. Modes were run separately for each applicable target and binder modality. All candidates subsequently underwent the shared BindFilter evaluation described in the main text. “Default” denotes the corresponding setting in the implementation used.

### NeuroBind

Peptide, VHH, and Antibody design modes were used for the corresponding binder modalities, with peptide length set to 60 residues. No custom templates, fixed positions, or target hotspots were specified. The NeuroBind-Deep model engine was used for all runs, with Ignore Distortions set to false.

### BoltzGen

Peptide, Nanobody, and Antibody modes were used with 500 generated designs and a final selection budget of 50. Minimum and maximum lengths were set to 30 and 120 residues, respectively. Diffusion batches were set to two, and cyclic design was disabled.

### RFAntibody

Antibody and Nanobody modes were used with 10 RFdiffusion backbone designs and five ProteinMPNN sequence designs per backbone, yielding up to 50 sequence candidates per target and modality. Target hotspots were A94 for TNF-alpha, A106 for PD-L1, and A164 for IL-6.

### FreeBindCraft

FreeBindCraft generated the results labeled BindCraft throughout the manuscript. The design, prediction, and template protocols and filters were set to Default. The interface protocol was AlphaFold2, binder lengths ranged from 30 to 60 residues, and designs were ranked by i_pTM. The number of final designs was set to 50.

### RFdiffusion3

Contigs were `20-120,/0,A1-164` for TNF-alpha, `20-120,/0,A1-212` for PD-L1, and `20-120,/0,A1-169` for IL-6. These specified binder lengths of 20–120 residues and the retained target-chain residue ranges. The infer origin strategy was Default, non-loopy conditioning was enabled, the step scale was 1.5, and 200 timesteps were used. Chain identifiers and residue numbers refer to the corresponding input structures. The number of designs was set to 50.

### Mutual Information Estimation

Mutual information between each computational metric and log_10_(K_D_), with K_D_ expressed in molar units, was estimated using the nearest-neighbor method of Kraskov *et al*. (2004), as implemented in scikit-learn’s `mutual_info_regression` (Pedregosa *et al*., 2011), with three neighbors and a fixed random seed of 42. Metric inputs were treated as continuous variables. Analyses used entries with positive measured K_D_ values and available values for the metric being evaluated; missing metric values were excluded separately for each estimate without imputation. Metrics with fewer than four valid observations or no variation among valid observations were excluded. The implementation scales continuous variables and adds small random perturbations to resolve repeated values. Estimates are reported in nats, with negative numerical estimates truncated to zero. Constant-valued metrics are reported as NA, whereas an estimated value of zero is reported as 0.000.

### Table Organization and Reporting Conventions

Association tables are ordered by descending association magnitude. Table S3 is grouped by target and modality, with methods ordered by descending median minimum ipSAE. Sorting was performed using full-precision values before rounding to three decimal places. NA indicates an unavailable or undefined estimate.

**Table S1A.** Absolute Spearman correlations with ordinal binding strength. Binding strength was encoded as No Binding = 0, Weak = 1, Medium = 2, and Strong = 3. Correlations were calculated using 2,630 entries. Absolute values indicate association magnitude without direction.

| **Metric** | **Backend** | **Absolute Spearman ρ** |
|---|---|---|
| Min ipSAE | Chai-1 | 0.323 |
| LIS | Chai-1 | 0.320 |
| Max ipTM | Chai-1 | 0.312 |
| Max ipSAE | Chai-1 | 0.310 |
| ipTM | Chai-1 | 0.294 |
| Mean ipTM | Chai-1 | 0.282 |
| Min ipTM | Chai-1 | 0.278 |
| Aggregate score | Chai-1 | 0.278 |
| EvoEF2 binding energy | Chai-1 | 0.255 |
| Interface energy / SASA | Chai-1 | 0.246 |
| Interface energy / SASA | Boltz-2 | 0.239 |
| EvoEF2 binding energy | Boltz-2 | 0.232 |
| pDockQ2 | Chai-1 | 0.221 |
| Min ipSAE | Boltz-2 | 0.219 |
| Max ipTM | Boltz-2 | 0.208 |
| ipTM | Boltz-2 | 0.196 |
| LIS | Boltz-2 | 0.188 |
| Max ipSAE | Boltz-2 | 0.174 |
| pTM | Chai-1 | 0.145 |
| pDockQ2 | Boltz-2 | 0.139 |
| Salt bridges | Chai-1 | 0.130 |
| EvoEF2 complex stability | Chai-1 | 0.128 |
| Salt bridges | Boltz-2 | 0.119 |
| Mean ipTM | Boltz-2 | 0.119 |
| Min ipTM | Boltz-2 | 0.114 |
| Radius of gyration | Boltz-2 | 0.113 |
| Disulfide bonds | Chai-1 | 0.094 |
| Confidence score | Boltz-2 | 0.082 |
| PRODIGY binding affinity | Chai-1 | 0.082 |
| EvoEF2 complex stability | Boltz-2 | 0.079 |
| Disulfide bonds | Boltz-2 | 0.066 |
| Radius of gyration | Chai-1 | 0.056 |
| pTM | Boltz-2 | 0.051 |
| Interface contacts | Boltz-2 | 0.043 |
| Buried interface SASA | Boltz-2 | 0.042 |
| Surface hydrophobicity | Boltz-2 | 0.039 |
| Binder interface fraction | Chai-1 | 0.038 |
| Surface hydrophobicity | Chai-1 | 0.038 |
| Non-interface hydrophobic patches | Boltz-2 | 0.031 |
| Interface residues | Boltz-2 | 0.030 |
| PRODIGY binding affinity | Boltz-2 | 0.028 |
| Non-interface hydrophobic patches | Chai-1 | 0.024 |
| Complex pLDDT | Boltz-2 | 0.019 |
| Interface residues | Chai-1 | 0.018 |
| pDockQ | Chai-1 | 0.018 |
| Inter-backend lDDT | Chai-1/Boltz-2 | 0.017 |
| Binder SASA | Chai-1 | 0.014 |
| Interface contacts | Chai-1 | 0.012 |
| Binder interface fraction | Boltz-2 | 0.010 |
| Mean pLDDT | Chai-1 | 0.010 |
| Binder SASA | Boltz-2 | 0.005 |
| Buried interface SASA | Chai-1 | 0.005 |
| pDockQ | Boltz-2 | NA |

**Table S1B.** Absolute Spearman correlations with experimentally measured K_D_. Correlations for individual computational metrics and affinity module were calculated using 108 entries with measured K_D_. Absolute values indicate association magnitude without direction.

| **Metric** | **Backend** | **Absolute Spearman ρ** |
|---|---|---|
| NeuroBind Affinity Module | NeuroBind | 0.635 |
| Binder SASA | Chai-1 | 0.484 |
| Surface hydrophobicity | Boltz-2 | 0.481 |
| Interface contacts | Chai-1 | 0.470 |
| Binder SASA | Boltz-2 | 0.467 |
| Surface hydrophobicity | Chai-1 | 0.458 |
| Disulfide bonds | Boltz-2 | 0.435 |
| Disulfide bonds | Chai-1 | 0.434 |
| Radius of gyration | Boltz-2 | 0.393 |
| Non-interface hydrophobic patches | Chai-1 | 0.373 |
| Binder interface fraction | Boltz-2 | 0.370 |
| Binder interface fraction | Chai-1 | 0.333 |
| pTM | Boltz-2 | 0.326 |
| Min ipSAE | Chai-1 | 0.259 |
| Non-interface hydrophobic patches | Boltz-2 | 0.256 |
| EvoEF2 complex stability | Boltz-2 | 0.254 |
| EvoEF2 complex stability | Chai-1 | 0.230 |
| Interface contacts | Boltz-2 | 0.226 |
| Interface residues | Chai-1 | 0.201 |
| Interface energy / SASA | Boltz-2 | 0.195 |
| LIS | Boltz-2 | 0.190 |
| Min ipTM | Boltz-2 | 0.184 |
| Radius of gyration | Chai-1 | 0.181 |
| Buried interface SASA | Chai-1 | 0.173 |
| EvoEF2 binding energy | Boltz-2 | 0.162 |
| PRODIGY binding affinity | Chai-1 | 0.161 |
| Mean ipTM | Chai-1 | 0.160 |
| Mean ipTM | Boltz-2 | 0.157 |
| Min ipTM | Chai-1 | 0.141 |
| ipTM | Boltz-2 | 0.135 |
| ipTM | Chai-1 | 0.110 |
| Max ipSAE | Boltz-2 | 0.107 |
| Max ipSAE | Chai-1 | 0.105 |
| Max ipTM | Chai-1 | 0.100 |
| Min ipSAE | Boltz-2 | 0.095 |
| Complex pLDDT | Boltz-2 | 0.090 |
| Max ipTM | Boltz-2 | 0.085 |
| pDockQ2 | Chai-1 | 0.066 |
| Interface energy / SASA | Chai-1 | 0.064 |
| Aggregate score | Chai-1 | 0.053 |
| pDockQ | Chai-1 | 0.052 |
| Mean pLDDT | Chai-1 | 0.047 |
| Salt bridges | Chai-1 | 0.045 |
| EvoEF2 binding energy | Chai-1 | 0.045 |
| Inter-backend lDDT | Chai-1/Boltz-2 | 0.044 |
| pDockQ2 | Boltz-2 | 0.033 |
| Confidence score | Boltz-2 | 0.032 |
| PRODIGY binding affinity | Boltz-2 | 0.022 |
| Salt bridges | Boltz-2 | 0.020 |
| Buried interface SASA | Boltz-2 | 0.012 |
| Interface residues | Boltz-2 | 0.010 |
| LIS | Chai-1 | 0.008 |
| pTM | Chai-1 | 0.004 |
| pDockQ | Boltz-2 | NA |

**Table S1C.** Absolute Spearman correlations with experimental expression status. Correlations were calculated using 2,630 entries, with expression encoded as not expressed = 0 and expressed = 1. Seven additional entries with expression annotations were excluded because their binding-strength labels were unknown, consistent with the shared analysis-cohort selection. Absolute values indicate association magnitude without direction.

| **Metric** | **Backend** | **Absolute Spearman ρ** |
|---|---|---|
| Binder SASA | Boltz-2 | 0.211 |
| Binder SASA | Chai-1 | 0.209 |
| Interface contacts | Boltz-2 | 0.169 |
| Non-interface hydrophobic patches | Boltz-2 | 0.162 |
| Interface contacts | Chai-1 | 0.157 |
| Non-interface hydrophobic patches | Chai-1 | 0.152 |
| PRODIGY binding affinity | Boltz-2 | 0.133 |
| PRODIGY binding affinity | Chai-1 | 0.126 |
| Interface residues | Chai-1 | 0.121 |
| Buried interface SASA | Boltz-2 | 0.121 |
| Interface residues | Boltz-2 | 0.119 |
| Buried interface SASA | Chai-1 | 0.118 |
| pTM | Chai-1 | 0.111 |
| Inter-backend lDDT | Chai-1/Boltz-2 | 0.108 |
| Radius of gyration | Chai-1 | 0.101 |
| EvoEF2 complex stability | Chai-1 | 0.100 |
| Interface energy / SASA | Boltz-2 | 0.094 |
| Interface energy / SASA | Chai-1 | 0.092 |
| pDockQ2 | Chai-1 | 0.088 |
| Mean pLDDT | Chai-1 | 0.088 |
| EvoEF2 binding energy | Chai-1 | 0.078 |
| Max ipTM | Chai-1 | 0.070 |
| ipTM | Boltz-2 | 0.069 |
| LIS | Boltz-2 | 0.069 |
| Salt bridges | Boltz-2 | 0.067 |
| Salt bridges | Chai-1 | 0.065 |
| Aggregate score | Chai-1 | 0.065 |
| Max ipTM | Boltz-2 | 0.061 |
| LIS | Chai-1 | 0.055 |
| Max ipSAE | Chai-1 | 0.052 |
| pDockQ2 | Boltz-2 | 0.052 |
| ipTM | Chai-1 | 0.051 |
| Radius of gyration | Boltz-2 | 0.049 |
| Complex pLDDT | Boltz-2 | 0.045 |
| pDockQ | Chai-1 | 0.044 |
| Confidence score | Boltz-2 | 0.044 |
| Min ipTM | Chai-1 | 0.042 |
| Mean ipTM | Chai-1 | 0.041 |
| Min ipSAE | Chai-1 | 0.035 |
| Binder interface fraction | Boltz-2 | 0.030 |
| pTM | Boltz-2 | 0.028 |
| Binder interface fraction | Chai-1 | 0.025 |
| EvoEF2 binding energy | Boltz-2 | 0.024 |
| Max ipSAE | Boltz-2 | 0.022 |
| EvoEF2 complex stability | Boltz-2 | 0.018 |
| Min ipTM | Boltz-2 | 0.015 |
| Mean ipTM | Boltz-2 | 0.015 |
| Surface hydrophobicity | Boltz-2 | 0.012 |
| Surface hydrophobicity | Chai-1 | 0.012 |
| Disulfide bonds | Chai-1 | 0.011 |
| Min ipSAE | Boltz-2 | 0.004 |
| Disulfide bonds | Boltz-2 | 0.001 |
| pDockQ | Boltz-2 | NA |

**Table S2.** Mutual information between computational metrics and experimentally measured binding affinity. Mutual information was estimated against log_10_(K_D_) using 108 entries with positive experimental K_D_ measurements. Values are reported in nats. Larger values indicate greater statistical dependence without specifying association direction. NA denotes an estimate not calculated for a constant-valued metric.

| **Metric** | **Backend** | **MI (nats)** |
|---|---|---|
| Binder SASA | Chai-1 | 0.355 |
| NeuroBind Affinity Module | NeuroBind | 0.331 |
| Interface contacts | Chai-1 | 0.327 |
| Min ipSAE | Chai-1 | 0.315 |
| Radius of gyration | Chai-1 | 0.282 |
| Binder SASA | Boltz-2 | 0.273 |
| Buried interface SASA | Boltz-2 | 0.255 |
| Non-interface hydrophobic patches | Boltz-2 | 0.253 |
| Buried interface SASA | Chai-1 | 0.213 |
| Disulfide bonds | Chai-1 | 0.202 |
| Salt bridges | Chai-1 | 0.197 |
| Interface residues | Chai-1 | 0.190 |
| Salt bridges | Boltz-2 | 0.190 |
| pTM | Chai-1 | 0.187 |
| Max ipTM | Chai-1 | 0.174 |
| Radius of gyration | Boltz-2 | 0.171 |
| PRODIGY binding affinity | Chai-1 | 0.162 |
| Binder interface fraction | Boltz-2 | 0.161 |
| Mean ipTM | Chai-1 | 0.159 |
| ipTM | Chai-1 | 0.150 |
| Binder interface fraction | Chai-1 | 0.147 |
| Mean pLDDT | Chai-1 | 0.145 |
| EvoEF2 complex stability | Boltz-2 | 0.142 |
| Interface residues | Boltz-2 | 0.115 |
| Min ipSAE | Boltz-2 | 0.114 |
| PRODIGY binding affinity | Boltz-2 | 0.113 |
| Interface contacts | Boltz-2 | 0.113 |
| Disulfide bonds | Boltz-2 | 0.108 |
| Surface hydrophobicity | Chai-1 | 0.106 |
| Min ipTM | Chai-1 | 0.104 |
| Max ipSAE | Chai-1 | 0.098 |
| pTM | Boltz-2 | 0.094 |
| Surface hydrophobicity | Boltz-2 | 0.088 |
| pDockQ | Chai-1 | 0.079 |
| pDockQ2 | Chai-1 | 0.077 |
| Complex pLDDT | Boltz-2 | 0.073 |
| Mean ipTM | Boltz-2 | 0.066 |
| Non-interface hydrophobic patches | Chai-1 | 0.062 |
| Min ipTM | Boltz-2 | 0.062 |
| EvoEF2 binding energy | Chai-1 | 0.059 |
| EvoEF2 complex stability | Chai-1 | 0.054 |
| LIS | Chai-1 | 0.023 |
| LIS | Boltz-2 | 0.023 |
| Max ipSAE | Boltz-2 | 0.012 |
| Aggregate score | Chai-1 | 0.005 |
| Confidence score | Boltz-2 | 0.000 |
| EvoEF2 binding energy | Boltz-2 | 0.000 |
| Inter-backend lDDT | Chai-1/Boltz-2 | 0.000 |
| Interface energy / SASA | Boltz-2 | 0.000 |
| Interface energy / SASA | Chai-1 | 0.000 |
| Max ipTM | Boltz-2 | 0.000 |
| ipTM | Boltz-2 | 0.000 |
| pDockQ2 | Boltz-2 | 0.000 |
| pDockQ | Boltz-2 | NA |

**Table S3.** Interface confidence of top-ranked binder designs across design methods. Median minimum ipSAE and the 25th–75th percentiles (Q1–Q3) are reported for the top 10 designs per method, target, and binder modality out of an initial sample size of 50 designs. Methods are ordered by descending median within each target and modality. Values are rounded to three decimal places. BindCraft denotes the FreeBindCraft implementation used in this study. No TNF-α BindCraft results were available.

| **Target** | **Modality** | **Method** | **Median Min ipSAE [Q1, Q3]** |
|---|---|---|---|
| IL-6 | Peptide | BindCraft | 0.826 [0.802, 0.861] |
| IL-6 | Peptide | NeuroBind | 0.731 [0.632, 0.808] |
| IL-6 | Peptide | BoltzGen | 0.354 [0.322, 0.653] |
| IL-6 | Peptide | RFdiffusion3 | 0.039 [0.020, 0.106] |
| IL-6 | VHH | NeuroBind | 0.538 [0.265, 0.648] |
| IL-6 | VHH | RFAntibody | 0.238 [0.015, 0.415] |
| IL-6 | VHH | BoltzGen | 0.236 [0.151, 0.313] |
| IL-6 | Fab | NeuroBind | 0.681 [0.575, 0.703] |
| IL-6 | Fab | BoltzGen | 0.423 [0.280, 0.572] |
| IL-6 | Fab | RFAntibody | 0.358 [0.137, 0.430] |
| PD-L1 | Peptide | BindCraft | 0.757 [0.749, 0.770] |
| PD-L1 | Peptide | NeuroBind | 0.739 [0.731, 0.754] |
| PD-L1 | Peptide | BoltzGen | 0.498 [0.338, 0.582] |
| PD-L1 | Peptide | RFdiffusion3 | 0.049 [0.039, 0.080] |
| PD-L1 | VHH | NeuroBind | 0.695 [0.691, 0.710] |
| PD-L1 | VHH | RFAntibody | 0.504 [0.413, 0.534] |
| PD-L1 | VHH | BoltzGen | 0.460 [0.441, 0.497] |
| PD-L1 | Fab | NeuroBind | 0.439 [0.399, 0.493] |
| PD-L1 | Fab | RFAntibody | 0.391 [0.283, 0.505] |
| PD-L1 | Fab | BoltzGen | 0.241 [0.111, 0.319] |
| TNF-α | Peptide | NeuroBind | 0.808 [0.780, 0.834] |
| TNF-α | Peptide | BoltzGen | 0.790 [0.743, 0.811] |
| TNF-α | Peptide | RFdiffusion3 | 0.021 [0.014, 0.054] |
| TNF-α | VHH | NeuroBind | 0.462 [0.442, 0.519] |
| TNF-α | VHH | BoltzGen | 0.259 [0.134, 0.392] |
| TNF-α | VHH | RFAntibody | 0.152 [0.140, 0.182] |
| TNF-α | Fab | NeuroBind | 0.464 [0.444, 0.524] |
| TNF-α | Fab | BoltzGen | 0.118 [0.111, 0.138] |
| TNF-α | Fab | RFAntibody | 0.032 [0.018, 0.165] |

